# Interspecies competition between *Plasmodium falciparum* and *Plasmodium knowlesi* in vitro

**DOI:** 10.64898/2026.12.16.774712

**Authors:** Jeremy S.E. Gower, Lachlan Webb, Jenny M. Peters, David Khoury, Karen Day, Fiona H. Amante, Bridget E. Barber

## Abstract

In Malaysia, the incidence of malaria caused by the zoonotic parasite *Plasmodium knowlesi* has increased alongside the elimination of *P. falciparum* and *P. vivax*. However, whether the decline in cases of *P. falciparum* and/or *P. vivax* has contributed directly to the increase of *P. knowlesi* is unknown. Here, we investigated interactions between *P. knowlesi* and *P. falciparum* during blood-stage co-culture to explore whether interspecies competition could contribute to these epidemiological trends. Species-specific growth was monitored in mixed-species cultures initiated at different ratios using digital PCR and flow cytometry. Transwell inserts were used to physically separate the species while allowing exchange of culture medium, with the growth of each parasite assessed during exposure to mixed-species conditions. In direct co-cultures, *P. falciparum* consistently outcompeted *P. knowlesi* across starting ratios and progressively dominated mixed-species cultures. In Transwell cultures, no detectable interaction was observed at low parasite densities, whereas at higher parasite densities *P. knowlesi* growth was reduced despite physical separation of the species. These findings demonstrate an asymmetric interaction between *P. falciparum* and *P. knowlesi* that is influenced by parasite density and does not require direct parasite contact. These results are consistent with competition for shared resources and/or inhibitory effects mediated through the shared extracellular environment. These findings provide insights into the dynamics of mixed-species malaria infections and may have implications for *P. knowlesi* epidemiology as human-only malaria species are eliminated from regions where zoonotic malaria remains endemic.

**Author Summary:** Humans can be infected with more than one malaria parasite species at the same time, but little is known about how these species interact and influence each other’s growth. This is particularly relevant in Southeast Asia, where malaria caused by the zoonotic parasite *Plasmodium knowlesi* has become an important public health problem, while *Plasmodium falciparum* is declining. We grew these two parasite species together under controlled laboratory conditions to determine whether either species affected the growth of the other. We found that *P. falciparum* consistently outcompeted *P. knowlesi*, progressively dominating mixed cultures. This competitive effect was more pronounced at higher parasite densities and persisted when the species were physically separated but shared the same culture medium, indicating that direct contact between species was not required. These findings suggest that the interspecies interaction may involve competition for shared resources and/or the release of soluble factors into the culture environment. Understanding these interactions may help explain the dynamics of mixed-species malaria infections and potential consequences of declining *P. falciparum* transmission in regions where human and zoonotic malaria parasites coexist.

## Introduction

*Plasmodium knowlesi* is a zoonotic malaria parasite transmitted between macaques and humans by forest-associated *Anopheles* mosquitoes and is now the predominant cause of malaria in Malaysia [1]. Its emergence has occurred alongside substantial reductions in malaria caused by the human-only species *P. falciparum* and *P. vivax*. In Sabah, Malaysia, the incidence of *P. falciparum* and *P. vivax* declined markedly during the 1990s and 2000s, whereas *P. knowles*i notifications increased more than 10-fold between 2004 and 2011 [2]. By 2017, *P. knowlesi* accounted for 98% of all reported malaria cases in Sabah, while *P. falciparum* and *P. vivax* approached elimination [3]. Malaysia has subsequently maintained zero indigenous cases of *P. falciparum* and *P. vivax* malaria since 2018, but *P. knowlesi* malaria remains an important public health challenge, with 1927 cases reported in 2024 [1]. Although improved recognition and molecular surveillance have contributed to increased detection of *P. knowlesi*, epidemiological evidence supports a genuine increase in incidence, driven in part by land-use changes and altered interactions among humans, macaques, and mosquito vectors [2–6]. Whether the decline in human-only malaria species has also reduced competitive pressure on *P. knowlesi* remains unknown.

Mixed-species malaria infections involving human-only *Plasmodium* parasites provide evidence that co-infecting species can influence one another within the same host. Longitudinal studies in co-endemic populations have demonstrated reciprocal fluctuations in species-specific parasitemia, with total parasite density appearing to remain below an upper threshold and individual species frequently reaching peak densities at different times [7,8]. These observations have been interpreted as evidence of cross-species regulation, although the relative contributions of host immunity, competition for erythrocytes and other resources, and parasite-mediated responses remain uncertain. Moreover, interactions between malaria species are not uniformly antagonistic. In Papua New Guinea, Holzschuh et al. reported that *P. malariae* density was 6.57-fold higher in individuals co-infected with *P. falciparum* than in those infected with *P. malariae* alone, although no general pattern of suppression or facilitation was identified across species [9]. These findings indicate that the interactions between parasite species may vary according to the species involved and the epidemiological context.

Experimental studies indicate that at least some malaria parasite interactions can occur independently of host immunity. Co-culture experiments using genetically distinct *P. falciparum* clones have demonstrated asymmetric competitive suppression, in which growth of one clone is reduced in mixed culture while the competing clone remains comparatively unaffected [10]. Other *in vitro* studies have shown that high parasite density can induce changes in asexual growth, transcription, and parasite survival, and that diffusible factors may influence asexual replication and commitment to sexual development [11,12]. Collectively, these studies support the existence of parasite-mediated, density-dependent growth regulation. However, interactions between *P. knowlesi* and *P. falciparum* have not been directly characterised under controlled experimental conditions.

In this study, we used mixed-species co-culture competition assays to investigate interactions between blood-stage *P. knowlesi* and *P. falciparum*, utilising the YH1-HS [13] and NF54 [14] strains, respectively. We first compared species-specific growth across a range of starting ratios to determine whether either species gained a competitive advantage during co-culture. Transwell assays were then used to determine whether any interaction persisted when the parasites were physically separated but shared the same culture medium, and whether the effect varied with starting parasite density.

## Results

### *P. falciparum* suppresses *P. knowlesi* growth in mixed-species co-culture

To assess interactions between *P. falciparum* (NF54) and *P. knowlesi* (YH1-HS), co-cultures were established and monitored for 7 – 8 days. Single-species monocultures were maintained in parallel to characterise baseline growth kinetics under identical conditions. Parasitemia of each species was quantified using digital PCR (dPCR) with overall culture growth monitored by flow cytometry. In monoculture, *P. knowlesi* (**Fig 1A**) exhibited an initial lag phase followed by consistent log-linear growth. In contrast, *P. falciparum* (**Fig 1B**) showed more rapid log-linear growth across all starting parasitemias, before growth slowed and parasite densities plateaued at approximately 200,000 – 400,000 copies/uL. Comparison of log-linear growth slopes (**Fig 1C**) demonstrated that the slope for *P. falciparum* was approximately 1.8-fold greater than that for *P. knowlesi*, although with some variation between experimental replicates.

**Fig 1.**
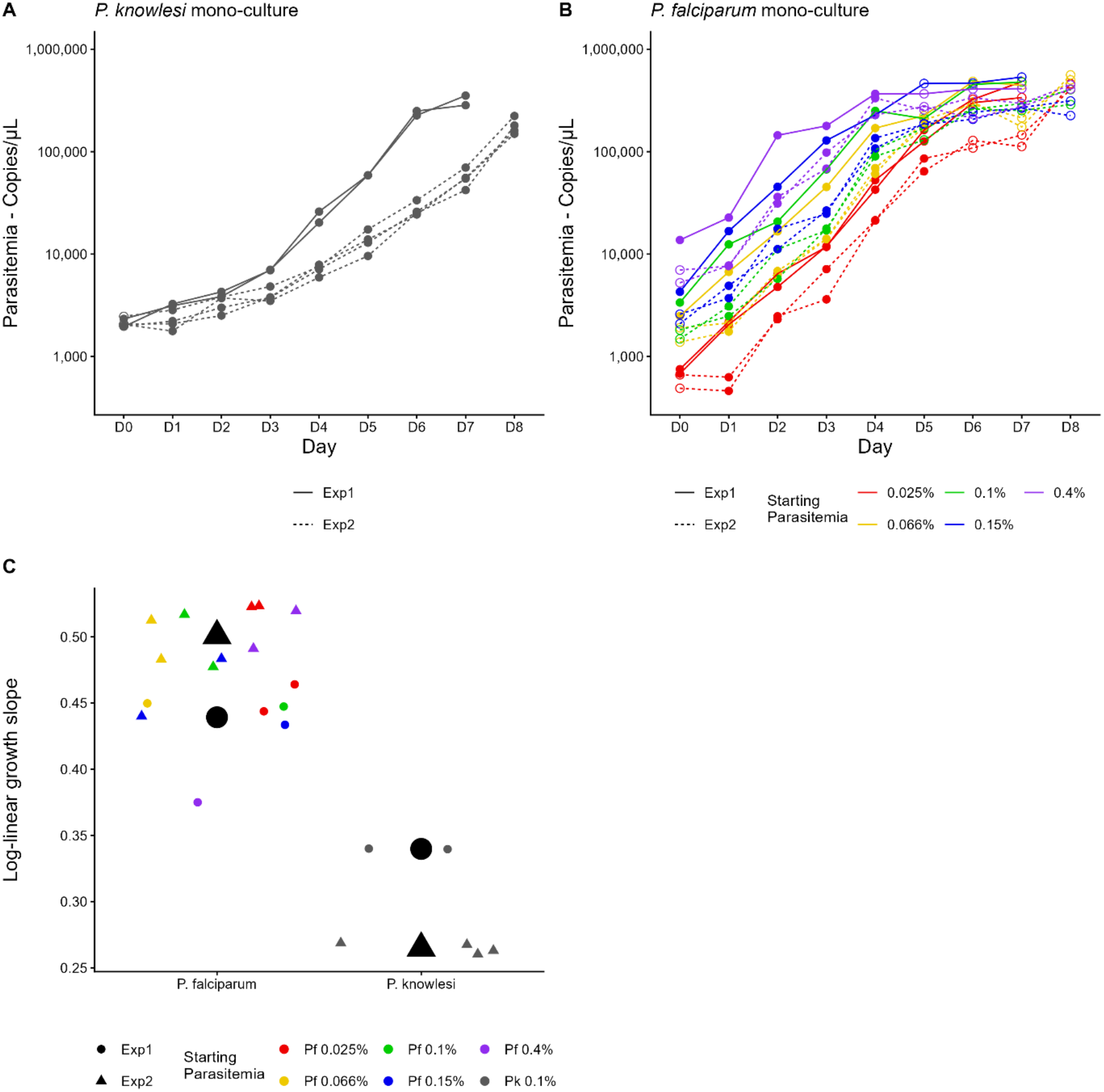
Comparison of P. knowlesi and P. falciparum growth in monocultures. (A) P. knowlesi and (B) P. falciparum growth measured by dPCR over 7 – 8 days in culture. P. knowlesi cultures were established at 0.1% parasitemia, while P. falciparum cultures were established at five starting parasitemias (0.025%, 0.066%, 0.1%, 0.15% and 0.4%). Each condition was repeated across two independent experiments. Starting parasitemias were determined by microscopy. (C) Log-linear growth slopes of P. knowlesi and P. falciparum, derived from mono-species growth curves. Small symbols represent individual cultures, and larger symbols indicate species means from each experiment.

In mixed-species co-culture, growth trajectories of the two species diverged. *P. falciparum* growth remained broadly comparable to that observed in the corresponding monocultures (**Fig 2**), whereas *P. knowlesi* growth was reduced in the presence of *P. falciparum*, particularly at higher starting proportions of *P. falciparum* (**Fig 2, G-J**).

**Fig 2:**
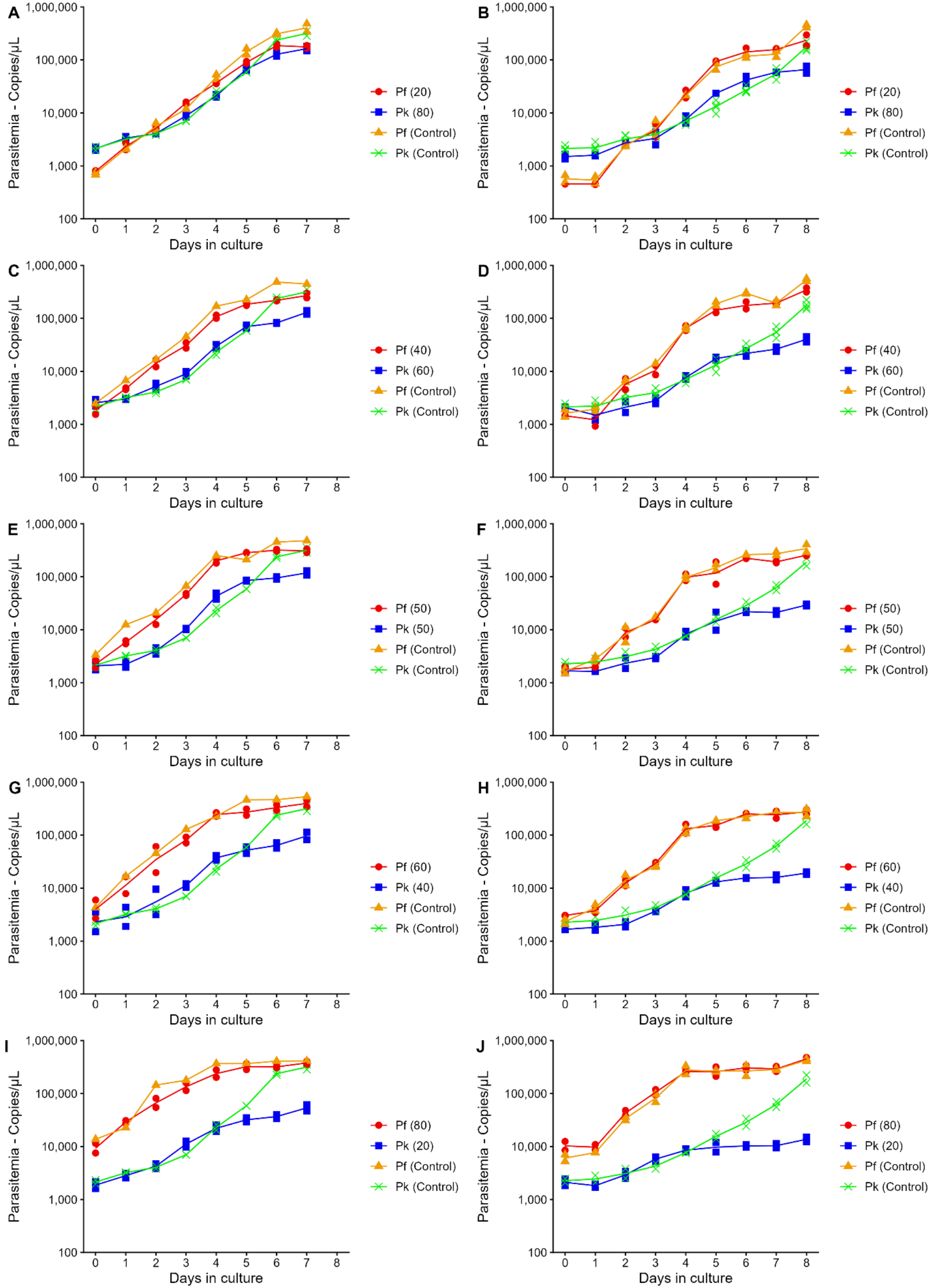
Growth of P. knowlesi and P. falciparum in mixed-species co-cultures. Parasite growth was quantified by dPCR during two independent co-culture experiments. Panels A, C, E, G and I represent Experiment 1; panels B, D, F, H and J represent Experiment 2. Initial P. knowlesi:P. falciparum ratios were 80:20 (A, B), 60:40 (C, D), 50:50 (E, F), 40:60 (G, H) and 20:80 (I, J). Mono-species control cultures were included for each species for comparison. Numbers in parentheses indicate the initial proportion (%) of each species. Points indicate individual replicate measurements and lines connect mean values of in-experiment replicates. Pk = P. knowlesi; Pf = P. falciparum

Consistent with these observations, estimated log-linear growth slopes were higher for *P. falciparum* than for *P. knowlesi* across all co-culture conditions (**S1 Fig A**). The relative difference between species varied according to the starting *P. falciparum: P. knowlesi* ratio (**S1 Fig B**). Ratios of *P. falciparum* to *P. knowlesi* growth slopes were highest when *P. falciparum* was initially present at low proportions and declined progressively as the starting proportion of *P. falciparum* increased. However, growth slope ratios were generally higher than those observed in the corresponding monocultures, indicating a relative growth advantage of *P. falciparum* in co-culture.

Changes in species composition over time further supported this observation. Regardless of the initial *P. falciparum*: *P. knowlesi* starting ratio, *P. falciparum* progressively increased in relative abundance and became the dominant species, while the proportion of *P. knowlesi* declined (**Fig 3**). Similar trends were observed in longer-term (14 day) co-culture experiments that incorporated periodic addition of fresh uninfected red blood cells (uRBCs) throughout the experiment (**S2 Fig**). In these cultures, *P. falciparum* likewise increased in relative abundance over time and became the dominant species across most starting ratios, indicating that the competitive advantage of *P. falciparum* was maintained under these alternative culture conditions.

**Fig 3.**
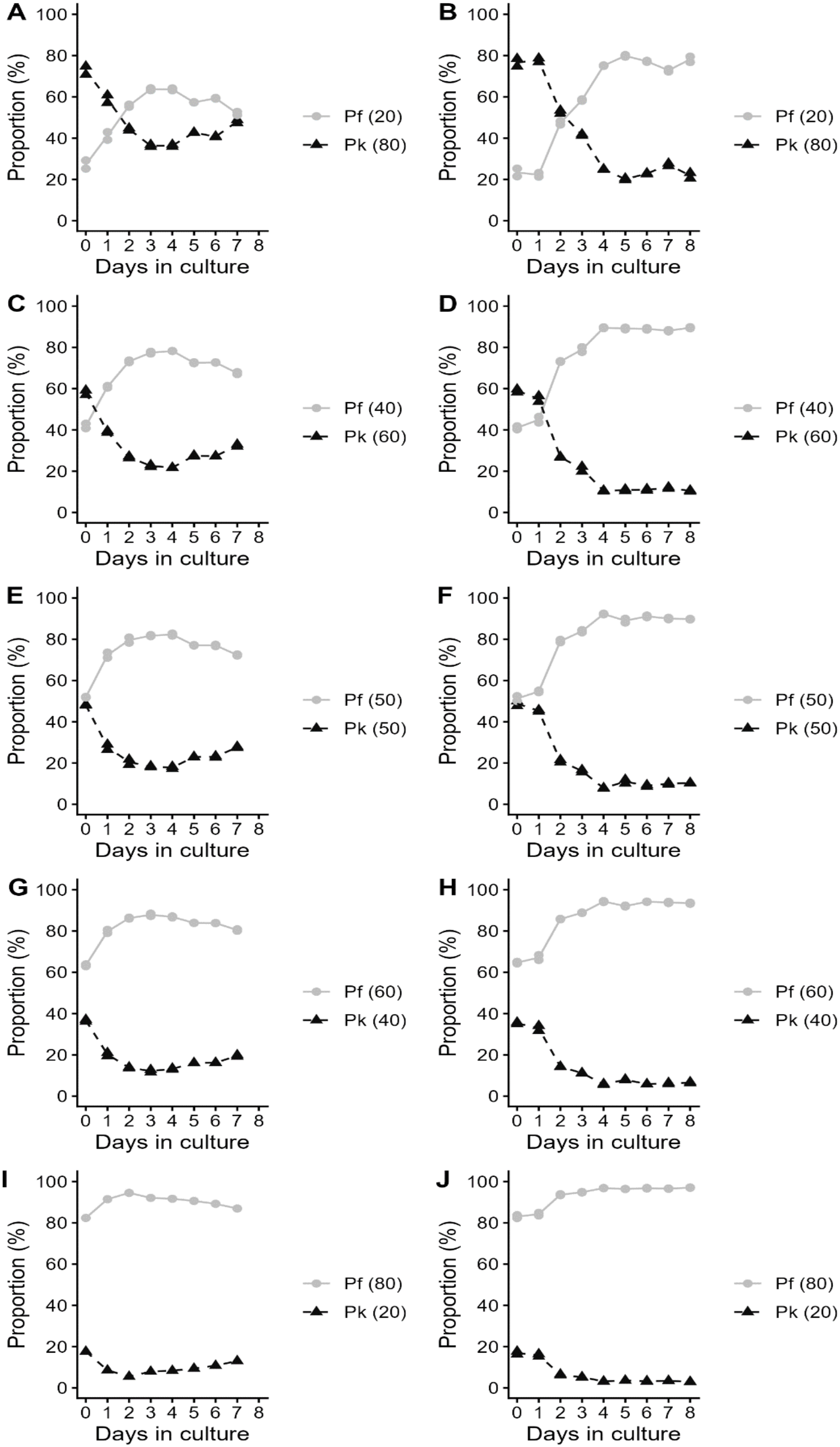
Changes in the relative abundance of P. knowlesi and P. falciparum during mixed-species co-culture. The relative proportion of P. knowlesi and P. falciparum within co-cultures was determined by dPCR at each sampling time point. Species proportions were calculated as the percentage of the total parasite population represented by each species. Panels A, C, E, G and I show Experiment 1, while panels B, D, F, H and J show experiment 2. Co-cultures were initiated at P. knowlesi:P. falciparum ratios 80:20 (A, B), 60:40 (C, D), 50:50 (E, F), 40:60 (G, H) and 20:80 (I, J). Points indicate individual replicate measurements and lines connect mean values of in-experiment replicates. Numbers in parentheses indicate the initial proportion (%) of each species. Pk = P. knowlesi; Pf = P. falciparum.

To further examine changes in growth dynamics throughout co-culture, instantaneous growth rates were analysed as a function of total parasitemia (**S3 Fig**). Two trends were apparent. First, *P. knowlesi* exhibited lower initial growth rates than *P. falciparum*. Second, the growth rates of both species declined progressively as parasite densities increased. Together, these findings suggest that the competitive advantage of *P. falciparum* emerges early during co-culture and persists as parasite densities increase.

### Transwell experiments reveal density-dependent suppression of *P. knowlesi* growth by *P. falciparum* in the absence of direct parasite contact

To investigate whether interactions between *P. falciparum* and *P. knowlesi* required direct cell-cell contact, Transwell experiments were used to physically separate the two species while allowing exchange of culture medium between the upper insert and lower well compartments (**S4 Fig**). Parasitemia was monitored using flow cytometry, while microscopy was used to determine starting parasitemias. At a low starting parasitemia (0.25%), growth of both species was similar between monoculture double-compartment controls (same species in both the insert and the well) and mixed-species Transwell co-cultures (**Fig 4**), suggesting minimal interaction under low-density conditions.

**Fig 4.**
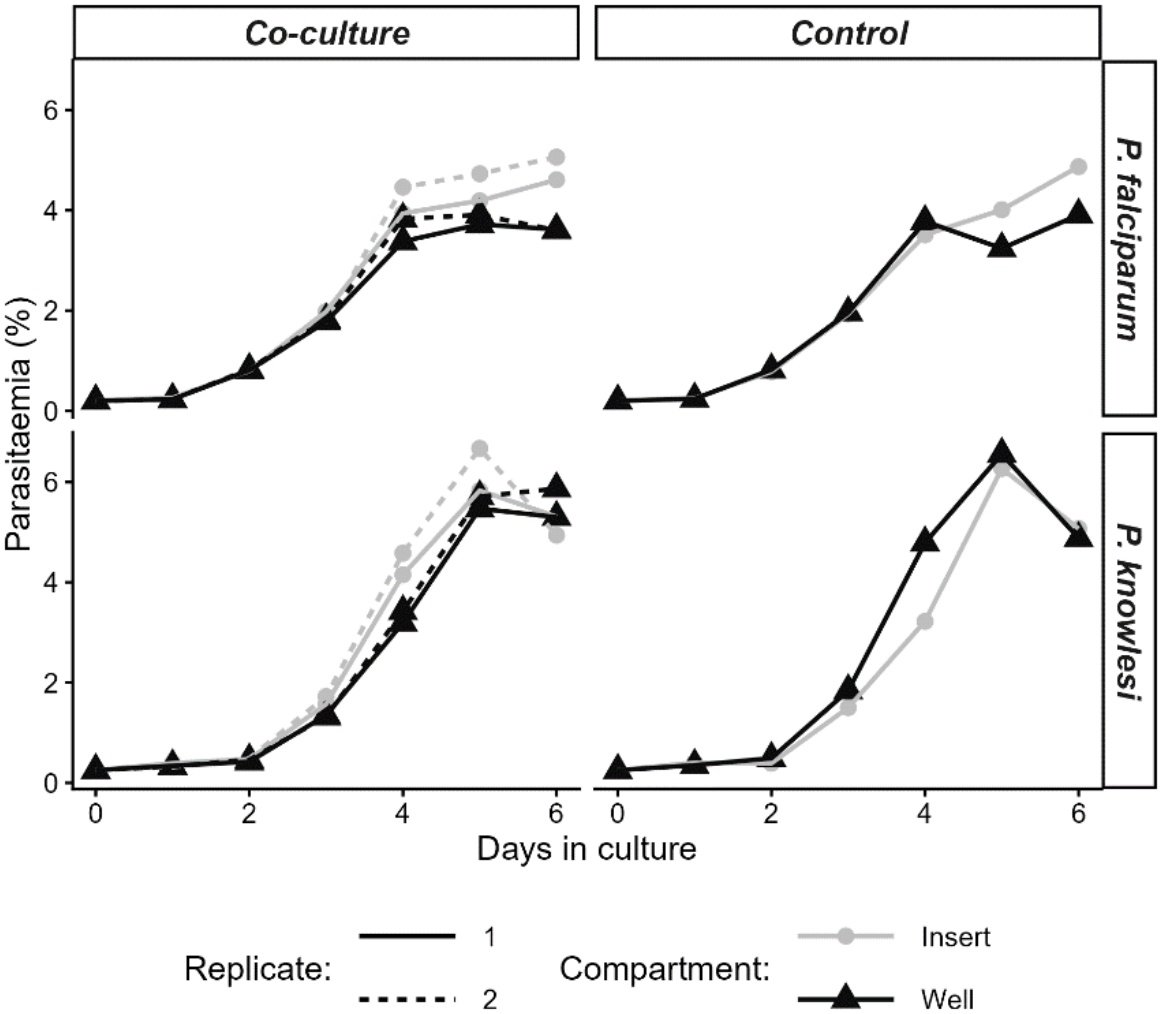
Growth of Plasmodium knowlesi and Plasmodium falciparum in low-density seeding Transwell co-cultures. Parasitemia (%) measured by flow cytometry during a 6-day Transwell experiment. Mono-species control cultures and mixed-species co-cultures were established in Transwell plates, with co-cultures initiated at a 50:50 P. knowlesi:P. falciparum ratio. Monocultures were established in singlet, and co-cultures were established in duplicate. Data are representative of a single experiment.

In contrast, more pronounced effects were observed when cultures were established at a high starting parasitemia (0.75%). For both species, growth was generally higher in single-compartment controls (insert-only or well-only cultures) than in either double-compartment controls (same species in both compartments) or mixed-species Transwell co-cultures (**Fig 5**). Mean growth trajectories are shown in **Fig 5**, with individual culture trajectories from both independent experiments shown in **S5 Fig**. Growth of *P. knowlesi* in the insert compartment was reduced when co-cultured with *P. falciparum* relative to both single- and double-compartment monoculture controls. This effect was less pronounced in the well compartment. Growth of *P. falciparum* in mixed-species co-cultures was comparable to or greater than that observed in double-compartment monoculture controls. Overall, these observations suggest that suppression of *P. knowlesi* growth by *P. falciparum* can occur without direct parasite contact and is more apparent at higher parasite densities.

**Fig 5.**
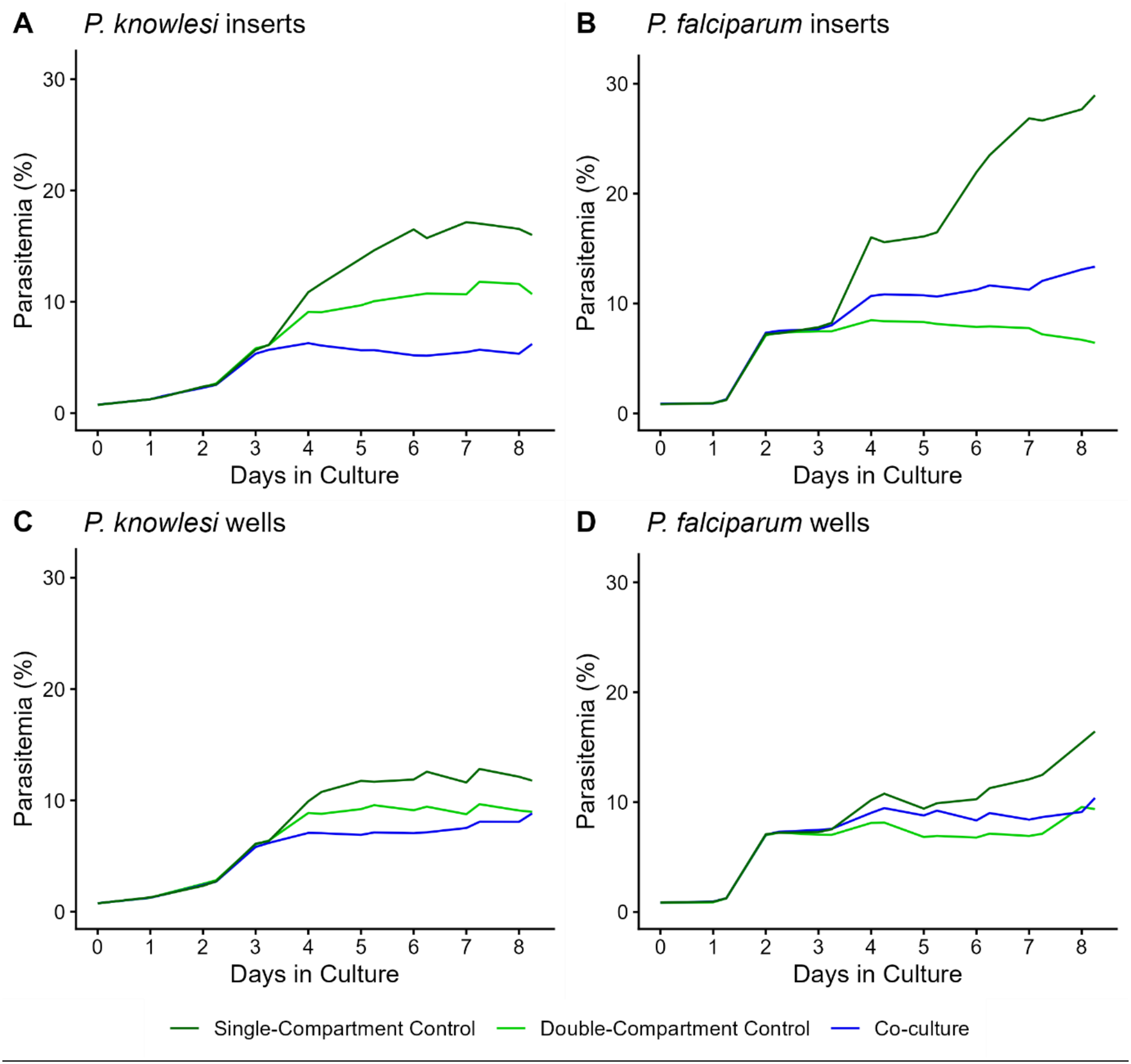
Growth of Plasmodium knowlesi and Plasmodium falciparum in high-density-seeding Transwell co-cultures. Parasitemia (%) measured by flow cytometry during an 8.5-day Transwell experiment. Mono-species control cultures and mixed-species co-cultures were established in Transwell plates, with co-cultures initiated at a 50:50 P. knowlesi:P. falciparum ratio. Growth of parasites within the insert and well compartments are shown separately for P. knowlesi inserts (A), P. falciparum inserts (B), P. knowlesi wells (C), and P. falciparum wells (D). Test cultures were established in duplicate. Control cultures were established in either singlet or duplicate. Data represent the mean parasitemia from two independent experiments, after averaging across duplicates within the experiments. Pf = P. falciparum, Pk = P. knowlesi.

Quantification of the change in parasitemia from initial seeding (Day 0) to Day 8.25 supported these observations (**Fig 6**). In the insert compartment, the increase in *P. knowlesi* parasitemia was smaller in mixed-species co-cultures than in single-compartment (p<0.001) and double-compartment (p=0.018) monoculture controls. Differences between culture conditions were less pronounced for *P. knowlesi* in the well compartment. For *P. falciparum*, the increase in parasitemia in mixed-species co-cultures was intermediate between that observed in single- and double-compartment monoculture controls. Total parasitemia across both insert and well compartments is shown in **S6 Fig**.

**Fig 6:**
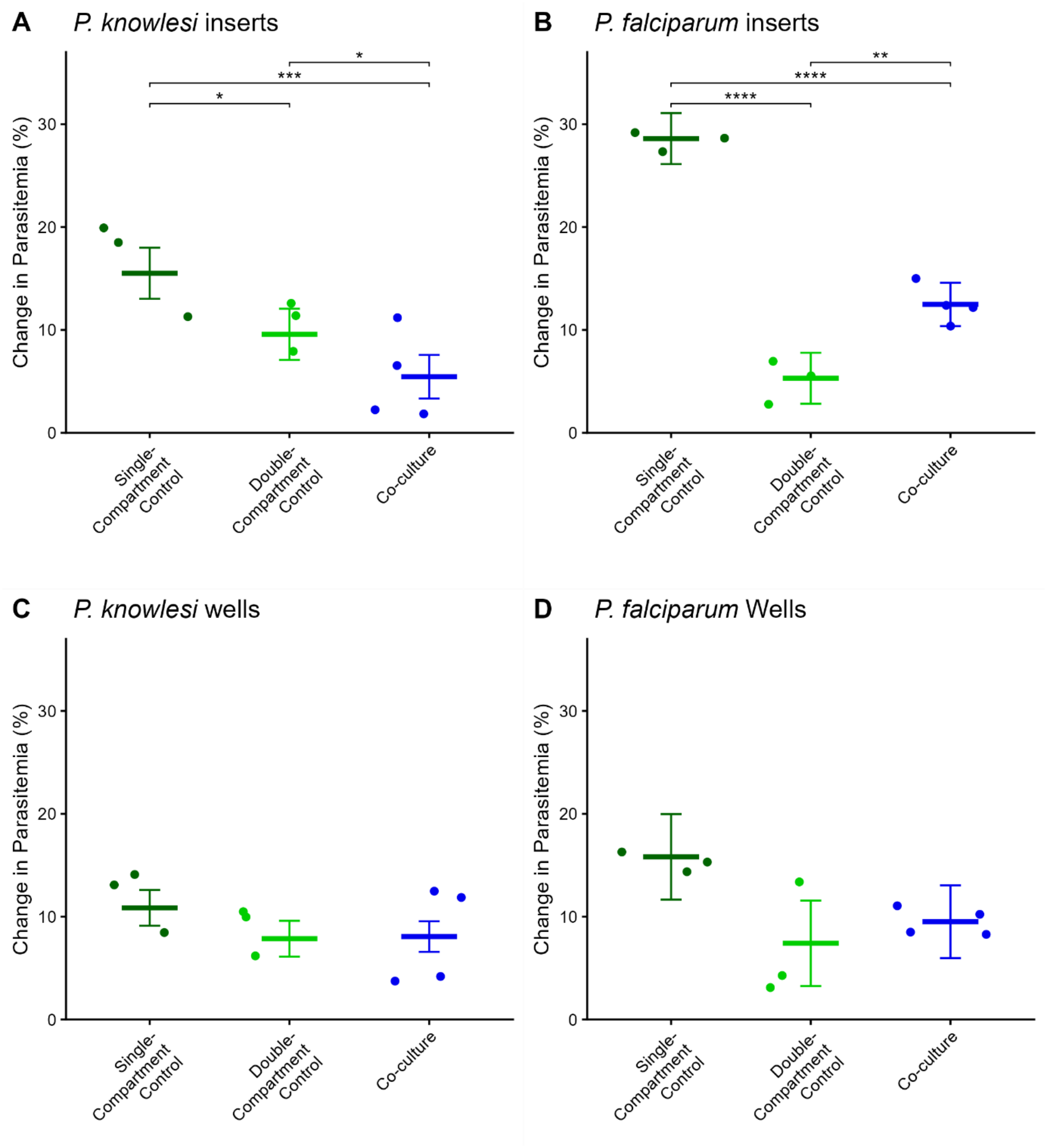
Change in parasitemia in high-density-seeding Transwell cultures. Change in parasitemia was calculated from baseline to day 8.25. Panels show P. knowlesi inserts (A), P. falciparum inserts (B), P. knowlesi wells (C), and P. falciparum wells (D). Groups include insert/well-only (single) controls, double compartment controls, and mixed species co-cultures. Points represent individual cultures and horizontal bars indicate group estimated marginal means (accounting for experiment effect) with 95% CI error bars from the ANOVA (pooled variance). Data from two independent experiments were pooled. Tukey HSD p values adjusted for multiple comparisons (if omnibus ANOVA was significant), with significance denoted by asterisks: * 0.01 < p ≤ 0.05; ** 0.001 < p ≤ 0.01; *** p ≤ 0.001; **** p ≤ 0.0001.

To explore whether the observed effects on parasite growth were reversible, inserts from mixed-species co-cultures were transferred to wells containing the same parasite species at Day 3.25 or Day 5.25. Partial recovery of *P. knowlesi* growth was observed following the Day 3.25 swap in the insert compartment, although this effect was not consistently observed across the other swap conditions (**S5 and S7 Figs**).

## Discussion

In this study, we investigated interactions between *P. knowlesi* and *P. falciparum* using mixed-species co-culture experiments and Transwell systems. In co-cultures, we found that *P. falciparum* consistently outcompeted *P. knowlesi* regardless of starting ratio, resulting in progressive *P. falciparum* dominance while *P. knowlesi* growth was reduced. Transwell experiments further demonstrated an inhibitory effect of *P. falciparum* on *P. knowlesi*, with this interaction being density-dependent and occurring in the absence of direct cell-cell contact. These findings provide evidence of interspecies interactions that may have implications for the dynamics of parasite growth in *P. falciparum*/*P. knowlesi* coinfections in endemic regions.

The competitive advantage of *P. falciparum* in co-culture can be partly explained by its higher intrinsic growth rate, with the log-linear growth slope approximately 1.8-fold greater than that of *P. knowlesi* in monoculture. However, the reduction in *P. knowlesi* growth in co-culture relative to monoculture, together with the relatively preserved growth of *P. falciparum*, suggests asymmetric competition between the two species. Similar asymmetric competitive interactions have been described in other parasite and microbial systems, with differences in resource utilisation, metabolic waste accumulation, or density-dependent signalling potentially contributing to competitive exclusion of the less fit species [15,16].

To investigate the mechanisms of the interaction between *P. knowlesi* and *P. falciparum* in the current study, a Transwell system was developed in which the two species shared culture medium while remaining physically separated. No effect was apparent under low-density seeding conditions, whereas a suppressive effect of *P. falciparum* on *P. knowlesi* growth emerged at higher densities despite physical separation of the parasites, indicating a density-dependent interaction that did not require direct cell-cell contact. Growth rates of both species also progressively declined as total parasitemia increased, consistent with density-dependent regulation described in both *in vitro* and epidemiological malaria studies [7,12]. Together, these findings suggest a possible role for diffusible factors. These could include signalling molecules, analogous to quorum-sensing systems described in other microorganisms and increasingly suggested in malaria parasites [10,12,17]. Previous studies have demonstrated that *Plasmodium spp*. can alter their behaviour in response to parasite density and can communicate through extracellular vesicles [12,18]. Such mechanisms could allow parasites to sense increasing population density and modulate growth accordingly [10,12]. Alternatively, increasing parasite biomass may alter the culture environment through nutrient depletion, accumulation of metabolic products, host-cell limitation, or release of other inhibitory molecules [19]. Importantly, the competitive advantage of *P. falciparum* was maintained in co-culture experiments in which cultures were periodically passaged into fresh medium containing uninfected red blood cells, suggesting that progressive resource depletion or waste accumulation alone may not fully explain the observed competitive dynamics. Further investigation will be required to distinguish between these potential mechanisms.

The competitive advantage displayed by *P. falciparum in vitro* may have implications for understanding mixed-species infections in endemic settings. In *P. falciparum* and *P. knowlesi* co-infections, *P. falciparum*-mediated inhibition of *P. knowlesi* may maintain *P. knowlesi* at low parasite densities. This may contribute to the finding that in countries outside of Malaysia such as Thailand, Indonesia, Vietnam and Myanmar, where *P. falciparum* and *P. vivax* remain endemic, *P. knowlesi* is commonly detected at low-parasitemia in mixed-species infections [20–24]. It is also possible that this may partly explain the fact that reports of high-parasitemia severe *P. knowlesi* infections are relatively rare in these countries, in contrast to Malaysia, where ~6 – 9% of patients with *P. knowlesi* malaria have severe disease, and hyperparasitemia is a common severity criterion [25,26]. Importantly, competitive suppression of *P. knowlesi* by *P. falciparum* may also contribute to under-detection of *P. knowlesi* by microscopy in co-endemic regions, with implications for surveillance. Finally, competitive suppression of *P. knowlesi* by *P. falciparum* raises the possibility that control of *P. falciparum* may contribute to an increase in incidence of *P. knowlesi*, as has occurred in Malaysia.

Beyond the potential implications for *P. knowlesi* epidemiology, our findings have broader relevance to understanding interactions among human-infecting *Plasmodium* species. While epidemiological studies have suggested that co-infecting malaria parasite species can regulate one another’s densities [7,9], distinguishing parasite-mediated interactions from those mediated by host immunity has been challenging. *P. falciparum* and *P. knowlesi* are currently the only two human-infecting malaria parasite species for which robust long-term blood-stage culture systems are established, providing a unique opportunity to investigate interspecies interactions under controlled experimental conditions. Our findings provide direct experimental evidence that interspecies growth regulation can occur independently of host immune responses. Similar interspecies interactions may influence parasite densities and the temporal dynamics of mixed-species malaria infections involving other *Plasmodium* species.

This study had several limitations. First, the number of biological replicates available for some experiments was limited. Consequently, the conclusions presented here are based primarily on the magnitude, direction and consistency of observed effects across independent experiments. Second, the study was restricted to a single *P. knowlesi* strain and a single *P. falciparum* strain. As substantial genetic and growth-related phenotypic diversity exists among malaria parasite populations and laboratory lines [27,28], the extent to which these findings are generalisable to other parasite strains and clinical isolates remains uncertain. In addition, blood products were obtained from donors in a non-endemic setting, and whether the observed competitive interactions differ in erythrocytes from individuals in malaria-endemic populations remains unknown. Finally, while Transwell experiments indicated that suppression of *P. knowlesi* growth was density dependent and did not require direct parasite contact, the underlying mechanisms remain unresolved. Further investigation using metabolomic, transcriptomic, and proteomic approaches, together with analysis of extracellular vesicle composition and function, may help identify the factors responsible for the observed competitive effects.

In conclusion, this study demonstrates that *P. falciparum* outcompetes and suppresses the growth of *P. knowlesi in vitro*. Suppression of *P. knowlesi* growth was apparent at higher parasite densities and occurred in the absence of direct parasite contact. These findings suggest that interspecies competition may involve competition for shared resources and/or inhibitory mechanisms mediated by diffusible factors. These interactions may have implications for the dynamics of mixed-species malaria infections and the changing epidemiology of malaria in regions where zoonotic and human malaria parasites coexist.

## Materials and Methods

### In vitro culture growth and maintenance

All parasite cultures were initiated from cryopreserved *Plasmodium-*infected red blood cells, using either *P. knowlesi* YH1-HS [13] or *P. falciparum* NF54 [14]. Cells were resuspended in complete medium comprising RPMI 1640 (Gibco, 22400-105) supplemented with hypoxanthine thymidine supplement (Gibco, 11067-030) and 10% heat-inactivated human serum (Australian Red Cross Lifeblood). Washed uRBCs (Australian Red Cross Lifeblood) were added to achieve a 5% hematocrit (HCT) and culture flasks gassed with a mixture of 5% O_2_, 5% CO_2_, and 90% N_2_ before incubation at 37 °C under static conditions. Cultures were monitored by microscopy using Giemsa-stained thin films. Medium was changed every 1 – 3 days, and cultures were sub-cultured with fresh uRBCs as required to maintain parasitemia between 1 – 5%.

### Co-culture competition experiments

*P. knowlesi* YH1-HS and *P. falciparum* NF54 monocultures were maintained in culture flasks under standard conditions for 6 - 8 days to establish consistent parasite growth before initiation of co-culture experiments (**S8 Fig**). Co-cultures were subsequently maintained for either 14 days with periodic addition of fresh uRBCs or 7 – 8 days without addition of fresh uRBCs.

For experiments performed without uRBC addition, single-species monocultures (controls) were established in 6-well plates at 5% HCT with a starting parasitemia of 0.1% for *P. knowlesi*, and 0.025%, 0.066%, 0.1%, 0.15% and 0.4% for *P. falciparum* (based on microscopy). Co-cultures were seeded with *P. knowlesi* at 0.1% parasitemia and *P. falciparum* at the parasitemia required to achieve *P. knowlesi:P. falciparum* starting ratios of 20:80, 40:60, 50:50, 60:40, and 80:20 (**S1 Table**).

For the uRBC addition cultures, monocultures (controls) were established in 6-well plates at 5% HCT at the lowest parasitemia, based on microscopy, for *P. knowlesi* and *P. falciparum* being tested in the co-culture. Co-cultures were established in 6-well plates according to **S2 Table** with a total parasitemia of 0.5% and maintained for up to 28 days.

Cultures were established in duplicate at 5% HCT in complete medium and incubated in a micro isolation chamber at 37 °C in 5% CO_2_, 5% O_2_, and 90% N_2_. Medium was changed daily, and samples collected for flow cytometry and dPCR for 7 - 8 days. Total parasitemia was monitored by flow cytometry using SYBR Green II while dPCR was used for species-specific quantification.

### Transwell growth experiments

To investigate whether interactions between *P. falciparum* and *P. knowlesi* in co-culture were mediated by direct cell-cell contact or soluble factors, Corning® Transwells™ (Merck, CLS3450) were utilised. *P. knowlesi* YH1-HS and *P. falciparum* NF54 were established in culture flasks and maintained under standard conditions for 6 – 8 days to establish consistent parasite growth. Cultures were diluted to 0.25% parasitemia for the low-density-seeding experiment and 0.75% parasitemia for the high-density-seeding experiments, as determined by microscopy.

Single-species control monocultures had the same species seeded in either the well compartment (“well only”) or the insert compartment (“insert only”), with uRBCs in the opposite compartment, or had the same parasite species seeded into both compartments (“double-compartment controls”) (**S4 Fig**). Mixed-species co-cultures had either *P. falciparum* or *P. knowlesi* seeded in the well compartment and the alternate species seeded in the insert compartment. All co-cultures were established in duplicate.

The well and insert compartments contained total volumes of 2.6 and 1.5 mLs, respectively, with cultures maintained at 5% HCT and incubated in a micro isolation chamber at 37 °C in 5% CO_2_, 5% O_2_, and 90% N_2_. Cultures were maintained for 6 - 9 days with medium changed on days 1, 2 and 4 for the low-density seeding experiment and daily for the high-density seeding experiments. No fresh uRBCs were added. Parasitemia was monitored by flow cytometry up to twice daily.

To assess whether the effects of co-culture were reversible following separation of the two species, insert-swapping experiments were performed during the high-density Transwell experiments. In the first experiment, inserts were transferred from a mixed species co-culture to wells containing the same parasite species after the day 3 afternoon sampling timepoint (day 3.25). In the second experiment, the “swap” inserts were transferred after either the day 3 or day 5 afternoon sampling timepoints (days 3.25 and 5.25, respectively). Following transfers, both inserts and wells contained the same parasite species (**S4 Fig**).

### Digital PCR assay

To enable species-specific quantification in mixed-species cultures, a duplex dPCR assay was developed using previously published primers and probes targeting the 18S ribosomal RNA gene of *P. knowlesi* and *P. falciparum* [29,30]. (**S1 Text, S3 - 4 Tables, S9 – 11 Figs**). The optimised assay was performed using the QIAcuity probe PCR kit (Qiagen, 250102) with Q solution (Qiagen, 210220) on a QIAcuity Digital PCR system (Qiagen) according to the manufacturer’s instructions. Cycling conditions were 95 °C for 2 min, followed by 40 cycles of 95 °C for 15 secs and 58 °C for 30 secs. Analysis was performed using QIAcuity Software Suite version 2.1.8.23.

### Flow cytometry

Total parasitemia in mixed-species co-cultures and single-species controls was quantified using an LSR Fortessa flow cytometer (BD Biosciences) running DIVA software version 8. The percentage of SYBR^+^ cells was determined using green fluorescence (530/30 bandpass filter) versus side-scatter-height (SSC-H). For each culture, 5 µL was stained with SYBR Green II (Thermo Fisher, S7563) diluted 1:1000 in Dulbecco’s phosphate-buffered saline. Samples were incubated for 30 min at room temperature in the dark, as previously described [31]. SYBR-stained uRBC samples were used as a negative control.

## Data analysis

Parasite density was quantified by either flow cytometry or dPCR up to twice daily (separated by 6 hours). Parasite growth curves were generated using GraphPad Prism v10.3.0 (GraphPad Software, San Diego, CA, USA) by plotting parasite density against time for each species. To assess changes in species composition over time, the relative proportion of *P. knowlesi* and *P. falciparum* within each mixed-species co-culture was calculated at each sampling timepoint by dividing the copy number of each species by the total parasite copy number.

Log-linear growth slopes were estimated for each species in each culture, including both mono-cultures and co-cultures, using simple linear regression between the log_10_-transformed parasite density (copies/uL) and the days in culture. The overall mono-culture log-linear growth slopes for each species within each experiment were estimated using mixed-effect models, with days in culture included as a fixed effect and culture replicate included as a random intercept. For all growth models, data points at the beginning or end of the growth curves that deviated from linearity (either before observable growth or after the culture had reached carrying capacity) were excluded from analysis. A growth rate ratio was calculated for each co-culture by dividing the *P. falciparum* log-linear growth rate by the corresponding *P. knowlesi* log-linear growth rate. To account for intrinsic differences in monoculture growth between species, each co-culture growth-slope ratio was then normalised by the corresponding monoculture growth-slope ratio from the same experiment.

Overall parasite growth in the Transwell experiments was quantified by calculating the change in parasitemia for each individual culture from the seeding amount to the final common timepoint and compared between experimental groups. To assess recovery following separation of the two species, the change in parasitemia from the insert-swap timepoint to the last common timepoint was calculated for cultures in which inserts were exchanged on day 3.25 or day 5.25.

Comparisons of changes in parasitemia between experimental groups in the Transwell experiments were performed with ANOVA, with experiment included as a covariate to account for batch effect. If the omnibus ANOVA was significant (p<0.0125; Bonferroni adjusted for 4 primary comparisons: *P. falciparum* and *P. knowlesi* in both the insert and well compartments), post hoc pairwise comparisons were performed using Tukey’s HSD test, and the adjusted p values were reported.

Analysis was done in R v4.5.2 (R Core Team, 2025).

## Acknowledgements

We thank Stacey Llewellyn for statistical support in the early phases of the project; Dr Angelica Tan, Dean Andrew and Sean Lynch for laboratory support and insightful discussions; and the QIMR Berghofer Flow Cytometry and Scientific Services departments for equipment use and maintenance.

